# Altered levels of functional proteins in oncocytic human choroid plexus epithelial cells

**DOI:** 10.64898/2026.12.14.774026

**Authors:** Brett A. Johnson, Tejas Thirumalai, Michelle I. Kim, Jessica M. Yeung, Juslyn Z. Chan, Frances A. Goyokpin, Erfan M. Zolfaghari, Ashley A. Nguyen, Michael J. Neel, Edwin S. Monuki

## Abstract

Oncocytic choroid plexus epithelial cells, which are characterized by excessive mitochondrial proliferation, are known to accumulate with age, but the functional impact of their oncocytic transformation is unknown. We used immunostaining and paired analyses to compare levels of various proteins in oncocytes and neighboring, unaffected cells. Across eight postmortem cases, significant decreases were detected for the secretory protein transthyretin, the most abundant transcript in the epithelial cells, as well as for NKCC1 and aquaporin 1, proteins involved in cerebrospinal fluid production. These changes implicate a contribution of oncocytosis to age-related, functional decline of the choroid plexus, with potential negative consequences to brain homeostasis. Significant increases were detected for nuclear encoded mitochondrial proteins (ATP synthase B and succinate dehydrogenase C) and for the lipid droplet proteins, perilipins 2, 3, and 5. Levels of some proteins, including tight junction proteins claudin 1, claudin 5, and occludin, differed significantly within individual cases despite not consistently showing differences across the eight cases, extending an emerging theme of individual differences in age-related changes to the choroid plexus.

## INTRODUCTION

Choroid plexus epithelial cells (CPECs) execute the many important functions of the choroid plexus that support brain homeostasis, producing the cerebrospinal fluid (CSF) and modulating its composition, forming the blood-CSF barrier by way of tight junctions, removing toxins from the CSF, and providing a gateway for immune cell entry into the brain [1–4]. CPECs likely become functionally impaired as they undergo a variety of age-related changes, including accumulation of Biondi body amyloid inclusions [5–7], lipofuscin [8] and lipid droplets [8–9], as well as oncocytic transformation [10–12], in which mitochondrial DNA mutations result in runaway mitochondrial proliferation [13]. Given the importance of the CSF to the maintenance of overall brain health, decreased function of the CPECs could cause a predisposition to neurodegenerative disease.

Oncocytic CPECs are observed in some choroid plexus tumors [14–16] as well as in inherited diseases of mitochondrial dysfunction such as Kearns-Sayre syndrome [17,18], Leigh syndrome [19,20], MELAS [21–23], and C12*orf*65 mutation [24]. Unlike in tumors and inherited conditions, age-related CPEC oncocytosis occurs exclusively in postmitotic cells, and therefore each oncocytic CPEC can bear a unique mitochondrial DNA mutation [11].

Age-related accumulation of CPEC oncocytes has been quantified as enlarged cells either displaying differential activity of enzymes encoded by mitochondrial DNA-encoded genes (cytochrome oxidase) versus nuclear-encoded mitochondrial genes (succinate dehydrogenase, SDH) [10,11,22,25] or possessing characteristic staining profiles after staining with hematoxylin and eosin [12]. As assessed using both methods, the age-related accumulation of oncocytic CPECs may be accelerated in the presence of neurological diseases such as multiple sclerosis, Parkinson’s disease, Huntington’s disease, and Alzheimer’s disease [11,12,25].

In Kearns-Sayre syndrome, oncocytic transformation of CPECs is associated with a failure of the choroid plexus to transport folate from blood into the CSF and with a failure to transport homovanillic acid from the CSF to the blood [18]. Potentially disruptive ultrastructural changes have also been observed in oncocytic CPEC tumors [16]. Hamperl, who originally recognized the commonality of the transformation across various epithelia, proposed that oncocytes no longer perform the special functions of the cells of origin, undergoing an effective “convergent differentiation” [26], although it seems possible that unique mitochondrial DNA mutations in different CPEC oncocytes might lead to differences in the functional impact of the transformation. In the present study, as an indirect step in characterizing functional changes accompanying CPEC oncocytosis, we have used immunostaining to evaluate the levels of proteins important to CPEC function, comparing oncocytes to unaffected CPECs in postmortem human tissue.

We find that overall levels of certain mitochondrial and lipid droplet proteins increase in oncocytes, apparently at the expense of proteins involved in CSF production and protein secretion. However, we also find that some CPEC functional proteins show little change and that there are marked differences in the effects of oncocytosis among different individuals, with some individuals also displaying significant changes in the levels of tight junction proteins.

## METHODS

### Tissue and immunostaining

Choroid plexus (glomus) was taken from the atrium/trigone of the lateral ventricle during cutting of fixed brains by the UCI Medical Center autopsy service (cases #1-7) or the UCI Alzheimer’s Disease Research Center (case #8) (see Table 1). For all cases, tissue specimens were embedded in paraffin and sectioned at 5-µm thickness by the Experimental Tissue Resource of the Pathology Department at UCI.

**Table 1.** Cases in this study.

| Case # | identifier<sup>1</sup> | age | sex | pmi<sup>2</sup> (h) | condition |
|---|---|---|---|---|---|
| 1 | 185324 | 58 | M | 46 | obesity, bipolar, ulcer |
| 2 | 363485 | 16 | M | 167 | undiagnosed type 1 diabetes (HbA1c 14.0), ADHD, asthma, hepatomegaly, cardiomegaly with accelerated atherosclerosis (up to 30%) |
| 3 | 894089 | 79 | F | 183 | Alzheimer’s disease |
| 4 | 499605 | 51 | M | 255 | congestive heart failure, spinal epidural abscess |
| 5 | 669478 | 91 | M | 130 | cholangiocarcinoma; hypertension, type 2 diabetes, chronic kidney disease, aortic valve replacement, abdominal aortic aneurysm, apnea, Alzheimer’s disease |
| 6 | 293088 | 65 | M | 126 | aortic dissection, pericardial tamponade |
| 7 | 797591 | 81 | M | n.a.<sup>3</sup> | myocardial infarct, coronary artery disease, hypertension, chronic obstructive pulmonary disease, lung adenocarcinoma |
| 8 | 791577 | 91 | M | 6 | Alzheimer's disease, Lewy Body pathology, limbic-predominant age-related TDP-43 encephalopathy, hippocampal sclerosis, aging-related tau astrogliopathy, cerebrovascular disease |

<sup>1</sup> Six-digit identifier tracking pathology specimens across various studies by our laboratory.
<sup>2</sup> Postmortem interval
<sup>3</sup> Not available

Sections were deparaffinized (xylenes followed by a descending series of ethanol concentrations to 50%), followed by washes in Tris-buffered saline, pH7.4 (TBS). Antigen retrieval was then performed in 10 mM sodium citrate, pH6 in a vegetable steamer for 20 minutes, followed by blocking in 5% donkey serum and 0.3% Triton X-100 in TBS. Sections were incubated overnight at 4°C with primary antibodies diluted in 1% donkey serum and 0.3% Triton X-100 in TBS. A 1:100 dilution of mouse monoclonal antibody to ATP synthase B (ATPB, Abcam, ab14730) was used in combination with 11 separate antibodies to other proteins found in CPECs (see Table S1 for antibody information). Primary antibodies were detected by using secondary antibodies (Table S1) incubated for 1 hour at room temperature in the same diluent used for the primary antibodies followed by counterstaining with Hoechst 33342 (Invitrogen) and coverslipping with Fluoromont G (Southern Biotech).

### Microscopy and image analysis

For most cases, imaging was performed using a Keyence BZ-X810 microscope, a monochromatic photodetector, a 40X objective (NA 0.95), and filter sets for DAPI (Hoechst signal), GFP (Alexa 488 signal - various CPEC proteins of interest), and Cy5 (Alexa 647 signal - ATPB). Oncocytes were identified while viewing only the Alexa 647 signal on the basis of their increased fluorescence intensity, enlarged size, and granular texture [12] (Fig. S1). After selecting an oncocyte, the Alexa 488 fluorescence was visualized, the microscope was focused, black balance was applied to a region in the ventricle space off the tissue, and the exposure was adjusted so that any signal in the epithelium in the field was just below saturation. A total of 20-25 multichannel images were collected from each section. Alternatively, some sections were scanned into whole slide images at 40x using an Aperio Versa 2 scanner in the ADRC neuropathology core.

Potential oncocytes were assessed using QuPath software, and only those with areas greater than 180 *μ*m^2^ [12,25] were included in the quantitative analysis. For quantification, proteins found in the CPEC cytoplasm were evaluated using QuPath (v 0.3.2), whereas proteins found in the apical membrane (aquaporin 1 and NKCC1) were evaluated using FIJI (Image J) (see Fig. S1). QuPath analysis involved tracing the oncocyte and six neighboring CPECs (avoiding immediately adjacent cells) while viewing the Hoechst and ATPB (Alexa 647) channels. Measurements of average intensity in the Alexa 488 channel were then exported. The intensities of the six neighboring CPECs were averaged and compared to the corresponding oncocyte in a paired analysis.

ImageJ analysis involved drawing line segments across the apical membrane of the oncocyte and six neighboring CPECs while viewing the ATPB and Hoechst channels (Fig. S1), saving the line segments as an ROI. The ROI file was then applied to a single channel image of the Alexa 488 signal, profiles were plotted, and the fluorescent intensities at the appropriate membrane location were collected. As for the QuPath analysis, the values for the six neighboring CPECs were averaged and compared to the value for the oncocyte in a paired analysis.

Prism 10 (GraphPad) was used for statistical analyses. Paired t-tests were used to evaluate differences between oncocytes and neighboring unaffected CPECs across individual sections. Differences (oncocyte minus unaffected CPECs) were expressed as percentages of the values obtained for the unaffected cells, and mean differences across donors were evaluated against the null hypothesis of no change using one-sample t-tests. Multiple annotators contributed to the image analysis for this study after establishing that variance among annotators was minimal (Fig. S2).

## RESULTS

### Oncocyte-associated decreases in proteins involved in CSF production and protein secretion are accompanied by increases in lipid droplet proteins and nuclear-encoded mitochondrial enzymes

Immunostaining for 11 different CPEC proteins was compared between oncocytes and neighboring, unaffected cells across eight postmortem human choroid plexus specimens collected from the atrium (trigone) of the choroid plexus. When evaluated across donors, significant increases and decreases in levels of several CPEC proteins were detected, while other CPEC proteins appeared unchanged.

As shown in Figure 1, oncocytosis was associated with significant decreases in the levels of the sodium-potassium-chloride cotransporter NKCC1, likely the main water pump in the CPEC apical membrane [27], as well as in the levels of the passive water channel aquaporin 1 (AQP1), which also should affect water partitioning across the CPEC membrane [28,29]. Oncocytes also possessed significantly lower levels of transthyretin (TTR), which transports thyroid hormone from blood to the CSF and which represents the most abundant transcript of CPECs [30,31]. TTR can bind and cleave the amyloid-beta peptide implicated in Alzheimer’s disease [32–34]. Mean levels of the tight junction protein claudin 5 (CLDN5) were also lower in oncocytes, although the difference did not quite reach statistical significance in a one-sample t-test (p = 0.054).

**Fig. 1.**
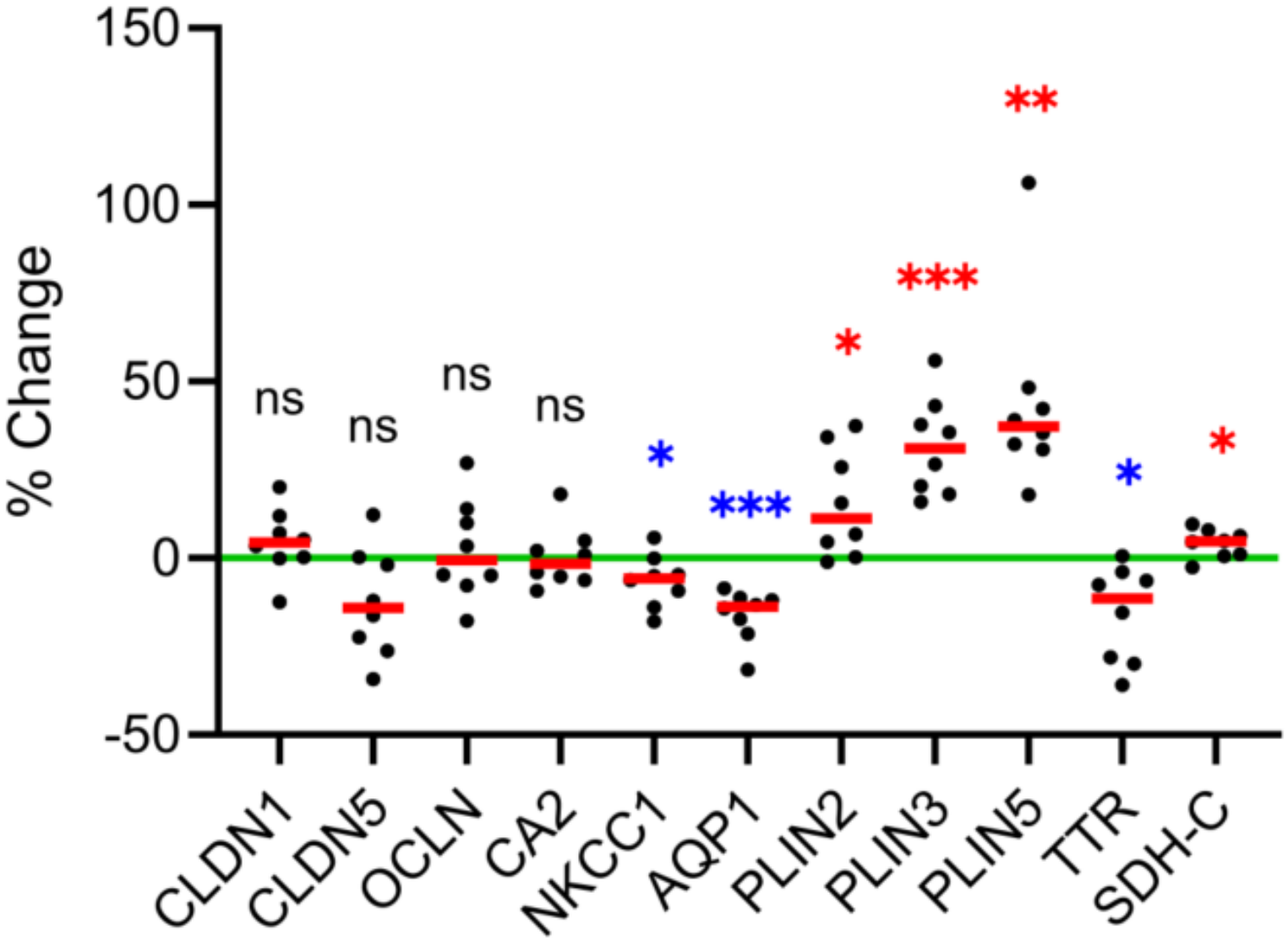
Levels of proteins differ between CPEC oncocytes and unaffected CPECs. The difference in immunofluorescence intensity between oncocytes and their neighbors was expressed as a percentage of the value in the unaffected cells for each of 11 antigens in eight specimens from separate donors. Plot symbols represent the mean percent difference for each case, and the means across the cases are represented as red bars. Statistical significance of the changes was determined by two-tailed one-sample t-tests against the null hypothesis of no difference (green line). Red asterisks represent significant increases, while blue asterisks represent significant decreases (***, p < 0.001; **, p < 0.01; *, p < 0.05). CLDN1, claudin 1; CLDN5, claudin 5; OCLN, occludin; CA2, carbonic anhydrase 2; NKCC1, sodium potassium chloride cotransporter 1; AQP1, aquaporin 1; PLIN2, perilipin 2/adipophilin; PLIN3, perilipin 3/TIP47; PLIN5, perilipin 5; TTR, transthyretin; SDH-C, succinate dehydrogenase C.

We have used increased levels of ATPB, a nuclear-encoded mitochondrial protein, as part of the identification of CPEC oncocytes [12]. Levels of another nuclear-encoded mitochondrial protein, succinate dehydrogenase (C-subunit, SDHC) were also significantly higher in oncocytes (Fig. 1).

In our study of age-related lipid droplet accumulation in CPECs [9] we noted enlarged CPECs that appeared to have an increased intensity of immunofluorescence for the lipid droplet storage protein, perilipin 2 (PLIN2, also known as adipophilin). In the present study, PLIN2 levels were indeed significantly higher in oncocytes than in unaffected CPECs (Fig. 1). Given the increased levels of PLIN2 in oncocytes, we also tested immunostaining for the lipid droplet proteins, perilipin 3 (PLIN 3, also known as TIP47), which is associated with lipid droplet synthesis, and perilipin 5 (PLIN5), which is associated with the tethering of lipid droplets to mitochondria [35]. Indeed, levels of both PLIN3 and PLIN5 were robustly higher in oncocytes (Fig. 1). Percent differences in levels of PLIN5, which showed the largest increase of the 11 proteins tested (Fig. 1) showed a statistically significant, negative association (r = -0.72, p = 0.047) with changed levels of TTR across donors (Fig. 2).

**Fig. 2.**
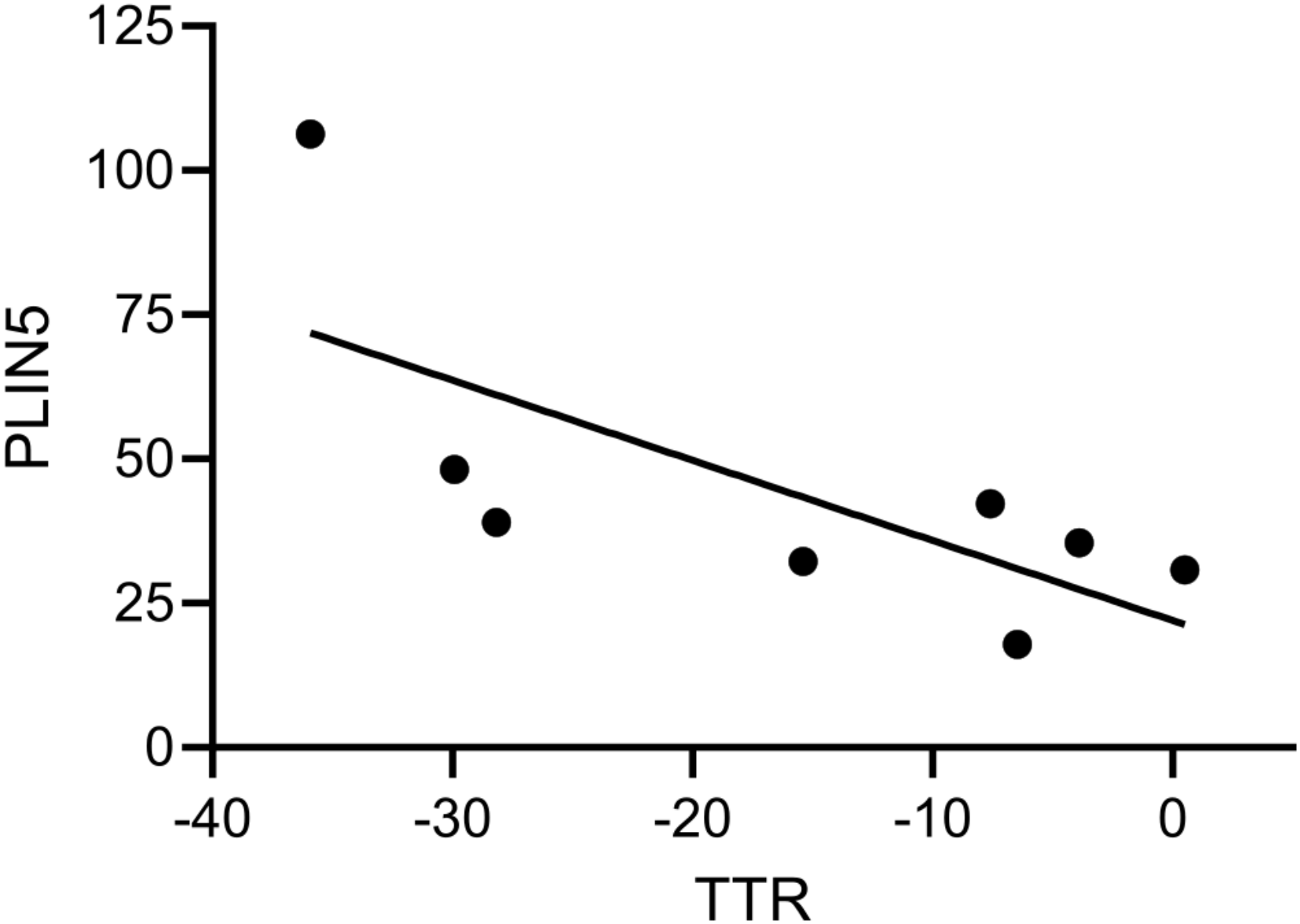
Percent changes in PLIN5 levels are negatively correlated with percent changes in TTR (r = -0.72, p = 0.047). Plot symbols represent individual donors.

Three of the CPEC proteins targeted in this study, the tight junction proteins claudin 1 (CLDN1) and occludin (OCLN) as well as carbonic anhydrase 2 (CA2), did not show evidence of oncocyte-related differences when evaluated across the eight choroid plexus specimens (Fig. 1).

### Individual differences in oncocyte-related changes

In addition to analyzing oncocyte-related changes across choroid plexus specimens from different individuals, we also analyzed changes within each case using paired t-tests involving each oncocyte and its neighboring, unaffected CPECs. The levels of statistical significance of these comparisons are given in Table 2, and the percent changes across each of the oncocytes in the individual sections are presented as violin plots in Figure 3.

**Fig. 3.**
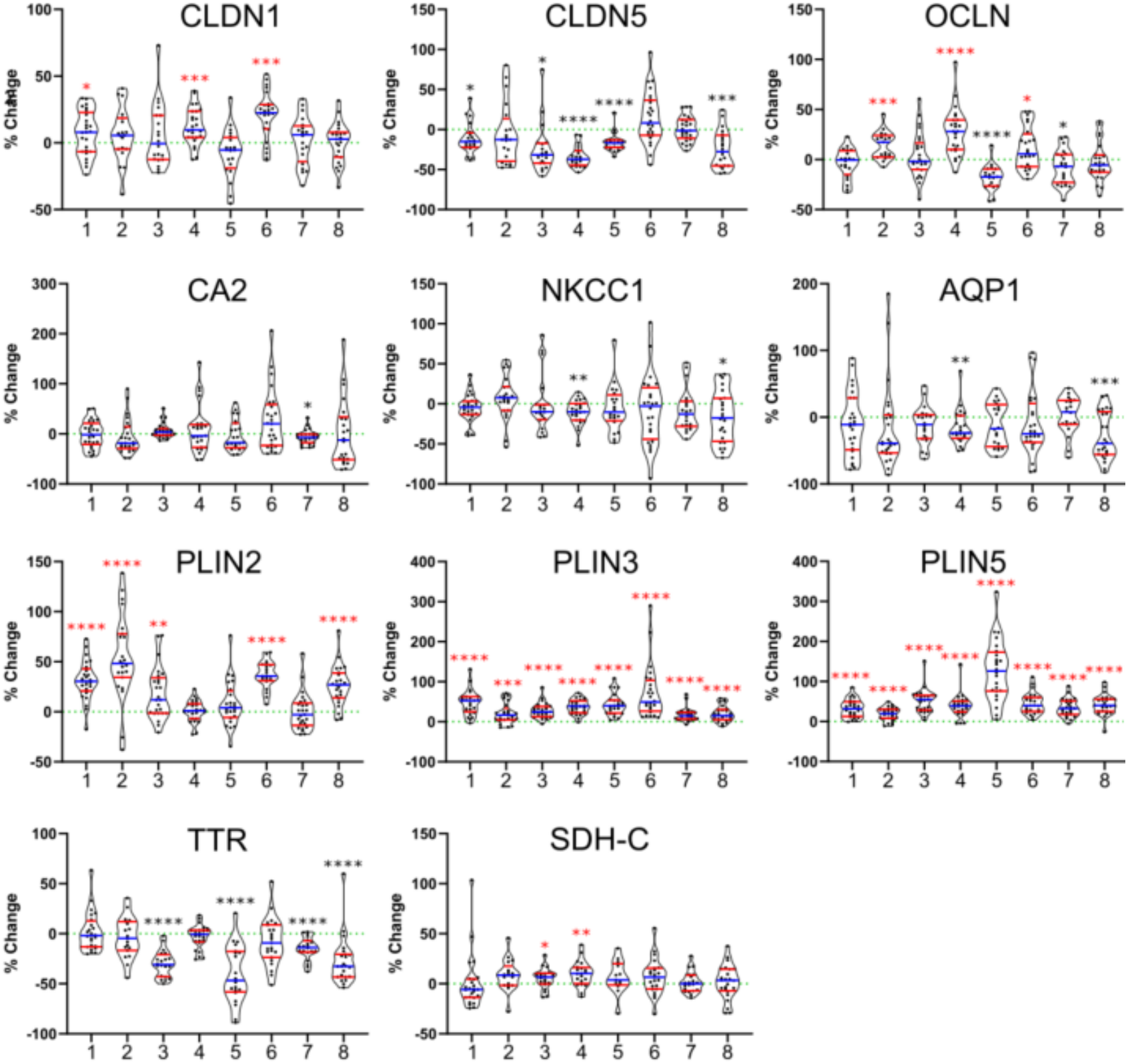
Cases differ in the magnitude of oncocyte-related changes in immunostaining intensity for most CPEC proteins. Each symbol represents the difference in fluorescence intensity between an oncocyte and the mean of six neighboring, unaffected CPECs, expressed as a percentage of the value for the unaffected cells. Case numbers are on the x-axis. Blue bars indicate medians, red bars indicate inter-quartile range, and dashed green lines indicate no change. Statistical comparisons were two-tailed, one-sample t-tests against null hypotheses of no change (****, p < 0.0001; ***, p < 0.001; ** p < 0.01, * p < 0.05). Red asterisks denote significant increases. Black asterisks denote significant decreases.

**Table 2.** Significance of changes across individual sections (2-tailed paired t-tests).

| case | Barrier |  |  | Water pumping |  |  | Lipid droplets |  |  |  |  |
|  | CLDN1 | CLDN5 | OCLN | CA2 | NKCC1 | AQP1 | PLIN2 | PLIN3 | PLIN5 | TTR | SDHC |
|---|---|---|---|---|---|---|---|---|---|---|---|
| 1 | ↑* | ↓* | ns | ns | ns | ns | ↑**** | ↑**** | ↑**** | ns | ns |
| 2 | ns | ns | ↑*** | ns | ns | ns | ↑**** | ↑*** | ↑**** | ns | ns |
| 3 | ns | ↓* | ns | ns | ns | ns | ↑** | ↑**** | ↑**** | ↓**** | ↑* |
| 4 | ↑*** | ↓**** | ↑**** | ns | ↓** | ↓** | ns | ↑**** | ↑**** | ns | ↑** |
| 5 | ns | ↓**** | ↓**** | ns | ns | ns | ns | ↑**** | ↑**** | ↓**** | ns |
| 6 | ↑**** | ns | ↑* | ns | ns | ns | ↑**** | ↑**** | ↑**** | ns | ns |
| 7 | ns | ns | ↓* | ↓* | ns | ns | ns | ↑**** | ↑**** | ↓**** | ns |
| 8 | ns | ↓*** | ns | ns | ↓* | ↓*** | ↑**** | ↑**** | ↑**** | ↓**** | ns |

\*\*\*\*, p < 0.0001; \*\*\*, p < 0.001; \*\* p < 0.01, \* p < 0.05

Particular proteins displayed strongly significant oncocyte-associated differences in immunostaining intensity within individual sections even when they were not found to differ consistently across postmortem specimens. For example, oncocytes had significantly higher levels of CLDN1 than unaffected cells in cases #4 and #6 despite not showing differences in statistical comparisons across cases. OCLN levels also differed significantly between oncocytes and unaffected cells in cases #2, #4 and #5 despite not showing differences across cases. Five of the eight cases showed oncocyte-related significant differences in CLDN5 staining, especially robust for cases #4, #5, and #8, consistent with the nearly significant difference for CLDN5 across the different cases.

The patterns of change among the proteins also differed greatly across different cases. Oncocytes in case #4 showed a strongly significant decrease in CLDN5, but a robust increase in immunofluorescence for both CLDN1 and OCLN, whereas oncocytes in case #5 showed strongly significant decreases in both CLDN5 and OCLN. Examples of OCLN immunostaining for cases #4 and #5 are shown in Figure 4, where the least affected oncocytes (yielding lowest values of oncocyte fluorescence intensity minus unaffected mean intensity) within each case are represented in panels a and c, and the most affected oncocytes are shown in panels b and d. An increase in OCLN is evident for case #4 (Fig. 4b), and a clearly evident decrease for case #5 is shown (Fig. 4c). It should be noted that while OCLN is a tight junction protein, immunostaining in all cases was most frequently localized to large puncta in the basal aspect of non-oncocytic CPECs (Fig. 4a-c), more rarely appearing along the apical membrane as in Figure 4d. In all cases, immunostaining for tight junction proteins CLDN1 and CLDN5 also failed to show localization consistent with tight junctions, instead appearing diffusely across the CPEC cell body (Fig. 4e,f).

**Fig. 4.**
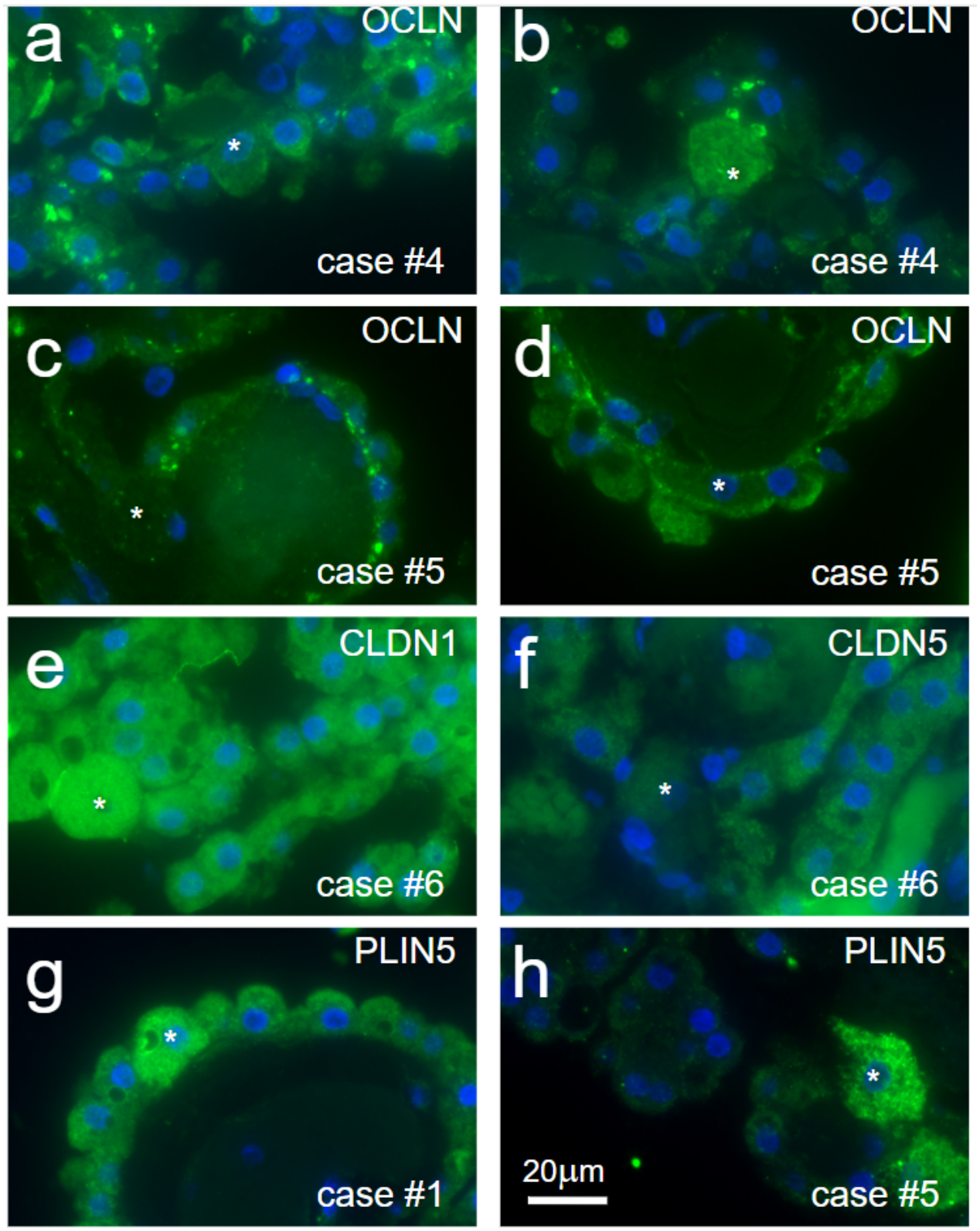
Examples of immunostaining show contrasting directions of oncocyte-related change for occludin in cases #4 and #5 (**a-d**), unexpected localization of the tight junction proteins occludin (**a-d**), claudin 1 (**e**), and claudin 5 (**f**), and the difference in the magnitude of change for perilipin 5 in cases #1 and #5. The greatest decreases detected for cases #4 and #5 are shown in **a** and **c**, respectively. The greatest increases for cases #4 and #5 are shown in **b** and **d**, respectively. The oncocytes most closely representing the mean oncocyte-related increases in perilipin 5 staining in cases #1 and #5 are shown in **g** and **h**, respectively. Asterisks denote oncocytes detected in the ATPB channel, which is not shown.

Although CPEC oncocytes in all cases showed strongly significant increases in lipid droplet proteins PLIN3 and PLIN5, the magnitude of the effect on PLIN5 was markedly greater in case #5 (Fig. 3). Examples near the mean magnitude of the increases in cases #1 and #5 are shown in Figure 4g,h. Immunoreactivity for PLIN2, PLIN3, and PLIN5 in oncocytes was distributed across the CPEC in small puncta (Fig. 4g,h), not rimming large vacuoles as was demonstrated for PLIN2 in our prior study on age-and adiposity-related accumulation of large lipid droplets [9].

## DISCUSSION

We have found that levels of proteins important to CPEC function are different between CPEC oncocytes and unaffected CPECs. There were significant reductions in NKCC1 and AQP1, which are implicated in CSF production [27–29], and in TTR, the most abundant transcript of CPECs [30,31]. In addition, there was a nearly significant decrease (p = 0.054) across cases in the tight junction protein CLDN5, which differed strongly in a subset of the cases. On the other hand, oncocytes possessed higher levels of the lipid droplet-associated proteins PLIN2, PLIN3, and PLIN5, as well as higher levels of the nuclear-encoded mitochondrial enzymes ATPB and SDHC. The increases in PLIN5 were negatively correlated with decreases in TTR.

Our overall findings are consistent with a general shift in the protein synthesis capacity of CPECs away from maintaining their normal functions, supporting the notion of Hamperl that oncocytes may lose the specialized functions of the epithelia of origin [26]. Despite significant oncocyte-related differences across cases and within a section, not all oncocytes in a given section showed obvious changes. These differences within a section could reflect different mitochondrial mutations with different functional consequences [11] or different stages of the oncocytic transformation.

Although age-related oncocytes do not account for a large percentage of CPECs at any given time [10–12], the potential reductions in water pumping (reduced NKCC1), secretion of chaperone proteins (reduced TTR), and barrier function (CLDN5) may contribute to an impairment in choroid plexus functions relevant to overall brain health. There remain several caveats, however. Reductions in CPEC TTR levels theoretically could reflect either decreased synthesis or increased release. CLDN5 appeared to be mis-localized away from tight junctions even in unaffected CPECs, so that the functional impact of reduced levels is unclear. In addition, increases in CLDN1 and OCLN that were detected in some cases may in part compensate for any reductions in CLDN5. Nevertheless, increased fragility of oncocytic tissue has long been noted [26], consistent with impairment in cell junctions.

Why did some individuals exhibit profound differences between oncocytes and unaffected CPECs for particular proteins while others did not? At the extreme, why would one case (#4) have robustly increased levels of occludin in oncocytes while another case (#5) would have robustly decreased levels of the same protein? The different donors were of widely different ages and had different underlying medical conditions and causes of death (Table 1). These differences may have resulted in different systemic stresses germane to the causes of oncocytosis and/or the turnover of the oncocytes once transformed. The donors also may have differed inherently in the susceptibility of particular mitochondrial genes to become mutated.

Some of the donors in the present study were outliers in our previous studies on other age-related changes to the choroid plexus. For example, CPECs in case #1 were previously found to have an extreme abundance of large lipid droplets, likely related to obesity [9]. Case #2, a 16-year old untreated type 1 diabetic, was found to have a much higher prevalence of intracellular Biondi body amyloid inclusions than would be predicted at his young age, and Biondi bodies in case #4 displayed extreme spatial clustering [7]. A much larger sample of cases with a higher throughput analysis will be needed to determine if these or other factors are indeed relevant to the different impacts of oncocytosis on CPEC proteins.

The robust increases in levels of lipid droplet proteins PLIN2, PLIN3, and PLIN5 in CPEC oncocytes were unexpected and, to our knowledge, unparalleled in prior studies. Although a case report of an oncocytic adrenal cortex tumor noted the presence of PLIN2 [36], and a case report of an oncocytic thyroid adenoma noted the presence of both PLIN2 and PLIN3 [37], none of these studies mentioned an increase in abundance relative to unaffected tissue.

The proximate causes and ultimate effects of the increases in perilipins in CPEC oncocytes are unclear. PLIN2, generally involved in lipid storage, and PLIN3, generally involved in lipid droplet synthesis, are present in most cells [35,38]. Abundant PLIN5, which tethers lipid droplets to mitochondria, is primarily associated with oxidative cell types such as brown adipocytes skeletal muscle, heart muscle, and liver [35,39], so that its presence in CPECs, which are similarly rich in mitochondria, is not surprising. Given the proliferation of mitochondria in oncocytes, a corresponding increase in mitochondrial-associated lipid droplets and their constituent proteins may naturally follow. On the other hand, PLIN5 participates in signal transduction to the nucleus in support of mitochondrial biogenesis [40], which suggests a potential involvement of PLIN5 in producing or exacerbating the oncocytic phenotype.

PLIN5 and lipid droplet-associated mitochondria are also associated with fatty acid oxidation [39]. We previously have reported that multiple, small Biondi body amyloid inclusions are more common in oncocytic CPECs compared to non-oncocytic CPECs [12], which tend to have Biondi bodies possessing any of a variety of larger morphologies [41]. Perhaps reactive oxygen species associated with fatty acid oxidation [42] participate in fragmentation of the Biondi body amyloid inclusions in the oncocytic CPECs.

In summary, our finding that aging-related oncocytic CPECs have reduced levels of proteins involved in CSF production, together with our findings of age-dependent accumulation of Biondi body amyloid inclusions [7], large lipid droplets [9], and nodular stromal fibrosis [43], expands our understanding of how aging of this tissue may put the brain at risk for neurodegeneration. Further research into the unexpected elevation of perilipins in CPEC oncocytes may provide additional insight into the regulation of mitochondrial biogenesis and the impact of oncocytosis in general.

## ACKNOWLEDGEMENTS

We thank UCI neuropathologists for tissue collection and staff at the Experimental Tissue Resource in the UCI Pathology department for preparing sections. We are deeply grateful to the donors and their families who made this research possible. Our research was funded in part by NIH awards P50AG016573 and P30AG066519 (ADRC) and R21MH109036 and R21AG064640 (ESM).

---

**Table S1.** Antibodies used in this study.

| Antibody | Abbreviation | Species | Vendor | Catalog # | Dilution |
|---|---|---|---|---|---|
| α-ATP synthase B | ATPB | mouse | Abcam | ab14730 | 1:100 |
| α-Claudin 1 | CLDN1 | rabbit | ThermoFisher | 71-7800 | 1:50 |
| α-Claudin 5 | CLDN5 | rabbit | Invitrogen | 34-1600 | 1:100 |
| α-Occludin | OCLN | rabbit | ThermoFisher | 40-6100 | 1:50 |
| α-Carbonic anhydrase 2 | CA2 | rabbit | ThermoFisher | PA5-78897 | 1:500 |
| α-Sodium potassium chloride cotransporter 1 | NKCC1 | rabbit | Proteintech | 13884-1-AP | 1:100 |
| α-Aquaporin 1 | AQP1 | rabbit | Millipore | AB2219 | 1:1000 |
| α-Perilipin 2 | PLIN2/ADFP | rabbit | ThermoFisher | PA1-16972 | 1:200 |
| α-Perilipin 3 | PLIN3/TIP47 | rabbit | Proteintech | 10694-1-AP | 1:50 |
| α-Perilipin 5 | PLIN5 | rabbit | Proteintech | 26951-1-AP | 1:50 |
| α-Transthyretin | TTR | sheep | Abcam | AB9015 | 1:2000 |
| α-Succinate dehydrogenase C | SDHC | rabbit | Invitrogen | PIPA579966 | 1:50 |
| Alexa 647-α-Mouse IgG |  | donkey | ThermoFisher | A-31571 | 1:200 |
| Alexa 488-α-Rabbit IgG |  | donkey | ThermoFisher | A-31573 | 1:200 |
| Alexa 488-α-Sheep IgG |  | donkey | ThermoFisher | A-21448 | 1:200 |

**Fig. S1.**
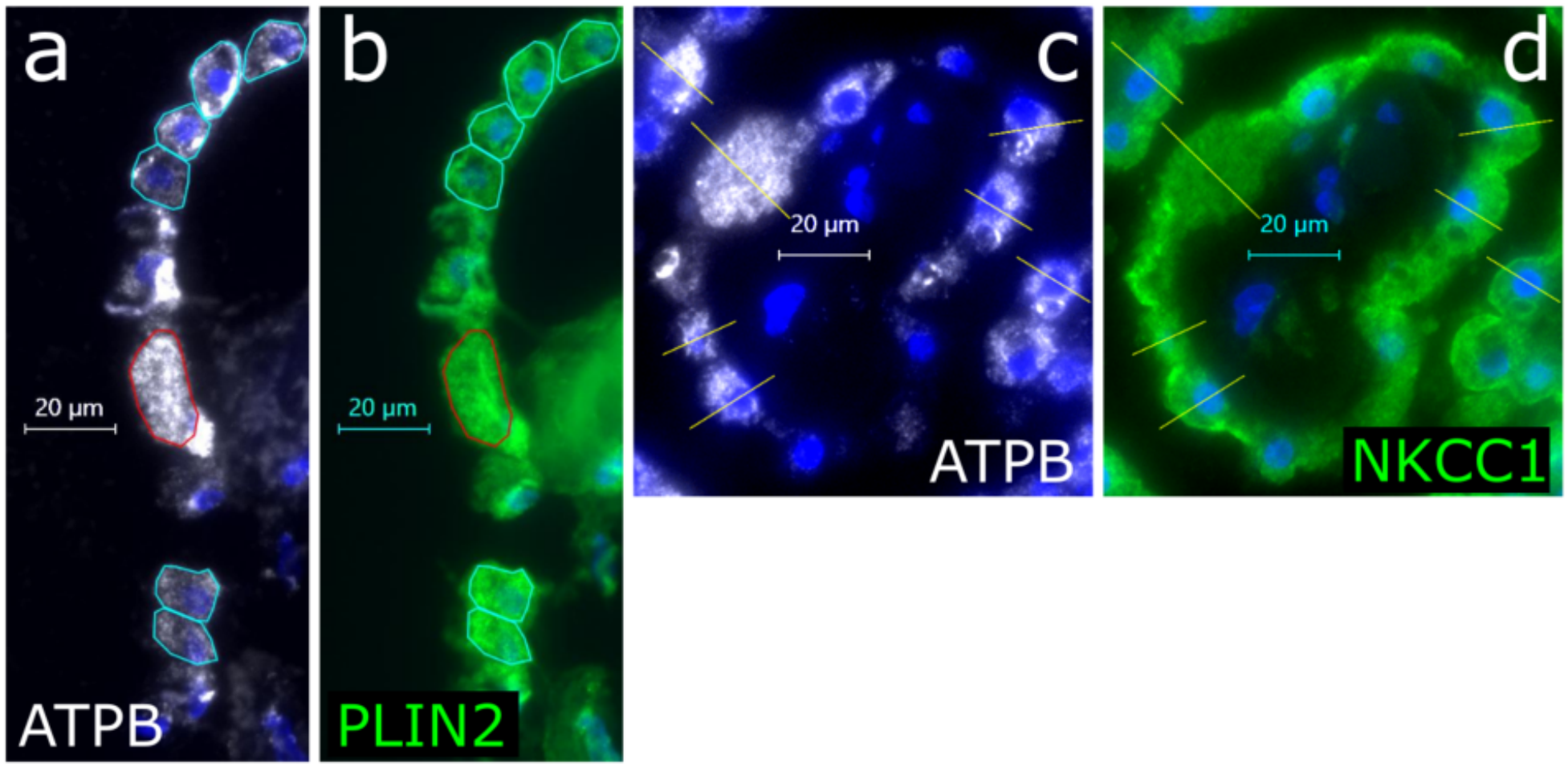
Examples of image analysis using QuPath (**a**,**b** - case #3) and ImageJ (**c**,**d** - case #4). Oncocytes are identified in the Alexa 647 channel (**a**,**c**) on the basis of their increased fluorescence intensity, granular texture, and increased size (> 180 *μ*m^2^). In QuPath analyses, the oncocyte and six neighboring CPECs are outlined, and the average fluorescence intensity is measured in the Alexa 488 channel (**b**), reflecting levels of the protein of interest. In ImageJ analyses, line segments are drawn perpendicularly across the apical membranes of the oncocyte and six neighboring CPECs, saved as an ROI, and applied to an image of the Alexa 488 channel (**d**). Profiles are plotted, and values of fluorescence intensity at the apical membrane are determined.

**Fig. S2.**
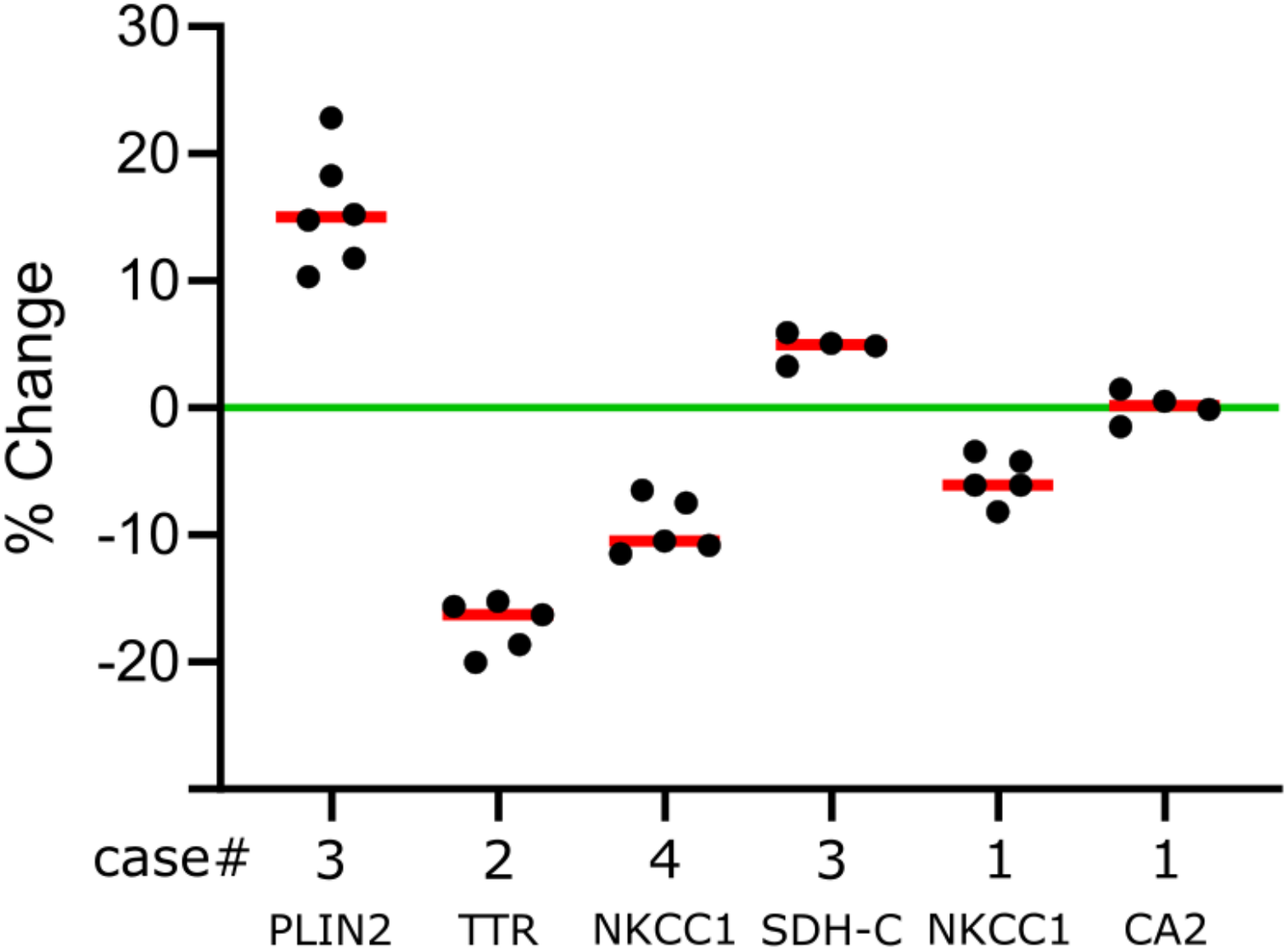
There is minimal variance among annotators evaluating the same images. Images from several sections were annotated and analyzed by multiple researchers contributing to this study. Points represent the mean percent difference in fluorescence intensity (oncocyte minus the average of six neighboring CPECs) for each annotator on each section, red bars represent the means across the different annotators, and the green line denotes no difference. There was little to no overlap between values obtained for the different sections (p < 0.0001, mixed-effects model (REML)).

## LITERATURE CITED

1. Ghersi-Egea JF, Strazielle N, Catala M, Silva-Vargas V, Doetsch F, Engelhardt B (2018) Molecular anatomy and functions of the choroidal blood-cerebrospinal fluid barrier in health and disease. Acta Neuropathol 135:337–361. 10.1007/s00401-018-1807-1

2. Lun MP, Monuki ES, Lehtinen MK (2015) Development and functions of the choroid plexus-cerebrospinal fluid system. Nat Rev Neurosci 16:445–457. 10.1038/nrn3921

3. Lehtinen MK, Bjornsson CS, Dymecki SM, Gilbertson RJ, Holtzman DM, Monuki ES (2013) The choroid plexus and cerebrospinal fluid: emerging roles in development, disease, and therapy. J Neurosci 33:17553–17559. 10.1523/JNEUROSCI.3258-13.2013

4. Spector R, Keep RF, Snodgrass SR, Smith QR, Johanson CE (2015) A balanced view of choroid plexus structure and function: Focus on adult humans. Exp Neurol 267:78–86. 10.1016/j.expneurol.2015.02.032

5. Biondi G (1933) Ein neuer histologischer Befund am Epithel des Plexus chorioideus. Z ges Neurol Psychiat 144:161–165.

6. Wen GY, Wisniewski HM, Kascsak RJ (1999) Biondi ring tangles in the choroid plexus of Alzheimer’s disease and normal aging brains: a quantitative study. Brain Res 832:40–46. 10.1016/s0006-8993(99)01466-3

7. Neel MJ, Vukalovich N, Porahang P, Zhao C, Huang W, Ghahremani S, Lin A, Sandhu O, Nguyen B, Pejhanfar K, Zolfaghari E, Shin E, Ricks-Oddie JL, Ringman JM, Guzman S, Chang PD, Johnson BA, Monuki ES (2026) Midlife nonlinearities across scale in Biondi body amyloid formation in the human choroid plexus. bioRxiv 2026.11.04.764372. 10.64898/2026.11.04.764372

8. Dunn J, Kernohan JW (1955) Histologic changes within the choroid plexus of the lateral ventricle: their relation to age. Proc Staff Meet Mayo Clin 30:607–616.

9. Espericueta NV*, Neel MJ*, Wang Y, Soo TJ, Porahang P, Goyokpin FA, Salehi RS, Khan S, Lee J, Maramica NB, Flores G, Kulkarni A, Plaha SS, Ghahremani S, Huang W, Smith Q, Chang P, Johnson BA, Monuki ES (2026) Inducible lipid storage and steatosis in the human choroid plexus associated with age and adiposity. bioRxiv 2026.05.21.725559. 10.64898/2026.05.21.725559

10. Cottrell DA, Blakely EL, Johnson MA, Ince PG, Borthwick GM, Turnbull DM (2001) Cytochrome c oxidase deficient cells accumulate in the hippocampus and choroid plexus with age. Neurobiol Aging 22:265–272. 10.1016/s0197-4580(00)00234-7

11. Campbell GR, Kraytsberg Y, Krishnan KJ, Ohno N, IZiabreva I, Reeve A, Trapp BD, Newcombe J, Reynolds R, Lassmann H, Khrapko K, Turnbull DM, Mahad DJ (2012) Clonally expanded mitochondrial DNA deletions within the choroid plexus in multiple sclerosis. Acta Neuropathol 124:209–220. 10.1007/s00401-012-1001-9

12. Yassa C, Zolfaghari E, Neel MJ, Riley Scanlon, Johnson BA, Monuki ES (2026) Age-associated oncocytic transformation correlates with an increased prevalence of small multiple Biondi body inclusions in human choroid plexus epithelial cells. bioRxiv 2026.05.27.728253. 10.64898/2026.05.27.728253

13. Guaraldi F, Zang G, Dackiw AP, Caturegli P (2011) Oncocytic mania: A review of oncocytic lesions throughout the body. J Endocrinol Invest 34:383–394. 10.3275/7506

14. Stefanko SZ, Vuzevski VD (1985) Oncocytic variant of choroid plexus papilloma. Acta Neuropathol 66:160–162. 10.1007/BF00688692

15. Sav A, Scheithauer BW, Mazzola CA, Ketterling SRP, Thompson SJ, Reilly MH (2010) Oncocytic choroid plexus carcinoma: case report. Clin Neuropathol 29:14–20. 10.5414/npp29014

16. Villanueva-Castro E, Muñuzuri-Camacho MA, Tena-Suck ML, Lara CS, Sánchez-Garibay C (2025) Oncocytic features in choroid plexus tumors: an integrative clinicopathological study. Cureus 17:e85331. 10.7759/cureus.85331

17. Tanjia K, Schon EA, DiMauro S, Bonilla E (2000) Kearns–Sayre syndrome: oncocytic transformation of choroid plexus epithelium. J Neurol Sci 178:29–36. 10.1016/s0022-510x(00)00354-3

18. Spector R, Johanson CE (2010) Choroid plexus failure in the Kearns-Sayre Syndrome. Cerebrospinal Fluid Res 7:14. 10.1186/1743-8454-7-14

19. Kepes JJ (1983) Oncocytic transformation of choroid plexus epithelium. Acta Neuropathol 62:145–148. 10.1007/BF00684932

20. Ohama E, Ikuta F, Nakamura N (1988) Mitochondrial abnormalities in choroid plexus of Leigh disease. Brain Dev 10:30–35. 10.1016/s0387-7604(88)80042-1

21. Ohama E, Ikuta F (1987) Involvement of choroid plexus in mitochondrial encephalomyopathy (MELAS). Acta Neuropathol 75:1–7. 10.1007/BF00686785

22. Cottrell DA, Ince PG, Wardell TM, Turnbull DM, Johnson MA (2001) Accelerated ageing changes in the choroid plexus of a case with multiple mitochondrial DNA deletions. Neuropathol Applied Neurobiol 27:206–214. 10.1046/j.1365-2990.2001.00315.x

23. Miyahara H, Matsumoto S, Kenji Mokuno K, Dei R, Akagi A, Mimuro M, Iwasaki Y, Yoshida M (2019) Autopsied case with MERRF/MELAS overlap syndrome accompanied by stroke-like episodes localized to the precentral gyrus. Neuropathol 39:212–217. 10.1111/neup.12551

24. Nishihara H, Omoto M, Takao M, Higuchi Y, Koga M, Kawai M, Kawano H, Ikeda E, Takashima H, Takashi Kanda H (2017) Autopsy case of the C12orf65 mutation in a patient with signs of mitochondrial dysfunction. Neurol Genet 3. 10.1212/NXG.0000000000000171

25. Cottrell DA, Blakely EL, Johnson MA, Ince PG, Turnbull DM (2001) Mitochondrial enzyme-deficient hippocampal neurons and choroidal cells in AD. Neurology 57:260–264. 10.1212/wnl.57.2.260

26. Hamperl H (1962) Benign and malignant oncocytoma. Cancer 15:1019–1027. https://doi.org/10.1002/1097-0142(196209/10)15:5<1019::AID-CNCR2820150519>3.0. CO;2-5

27. MacAulay N, Toft-Bertelsen TL (2023) Dual function of the choroid plexus: Cerebrospinal fluid production and control of brain ion homeostasis. Cell Calcium 116:102797. 10.1016/j.ceca.2023.102797

28. Nielsen S, Smith BL, Christensen EI, Agre P (1993) Distribution of the aquaporin CHIP in secretory and resorptive epithelia and capillary endothelia. Proc Natl Acad Sci USA 90:7275–7279. 10.1073/pnas.90.15.7275

29. Speake T, Freeman LJ, Brown PD (2003) Expression of aquaporin 1 and aquaporin 4 water channels in rat choroid plexus. Biochim Biophys Acta 1609:80–86. 10.1016/s0005-2736(02)00658-2

30. Janssen SF, van der Spek SJF, ten Brink JB, Essing AHW,. Gorgels TGMF, van der Spek PJ, Jansonius NM, Bergen AAB (2013) Gene expression and functional annotation of the human and mouse choroid plexus epithelium. PLoS ONE 8:e83345. 10.1371/journal.pone.0083345

31. Lun MP, Johnson MB, Broadbelt KG, Watanabe M, Kang Y, Chau KF, Springel MW, Malesz A, Sousa AMM, Pletikos M, Adelita T, Calicchio ML, Zhang Y, Holtzman MJ, Lidov HGW, Sestan N, Steen H, Monuki ES, Lehtinen MK (2015) Spatially heterogeneous choroid plexus transcriptomes encode positional identity and contribute to regional CSF production. J Neurosci 35:4903–4916. 10.1523/JNEUROSCI.3081-14.2015

32. Schwarzman A, Gregori L, Vitek M, Lyubski S, Strittmatter WJ, Enghilde JJ, Bhasin R, Silverman J, Weisgraber K, Coyle PK, Zagorski MG, Talafous J, Eisenberg M, Saunders AM, Roses AD, Goldgaber D (1994) Proc Natl Acad Sci USA 91:8368–8372. 10.1073/pnas.91.18.8368

33. Costa R, Gonçalves A, Saraiva MJ, Cardoso I (2008) Transthyretin binding to A-Beta peptide – Impact on A-Beta fibrillogenesis and toxicity. FEBS Lett 582:936–942. 10.1016/j.febslet.2008.02.034

34. Li X, Zhang X, Ladiwala ARA, Du D, Yadav JK, Tessier PM, Wright PE, Kelly JW, Buxbaum JN (2013) Mechanisms of transthyretin inhibition of B-amyloid aggregation in vitro. J Neurosci 3:19423–19433. 10.1523/JNEUROSCI.2561-13.2013

35. Najt CP, Devarajan M, Douglas G. Mashek DG (2022) Perilipins at a glance. J Cell Sci 135:jcs259501. 10.1242/jcs.259501

36. Al-Zaid T, Alroy J, Rolf Pfannl R, Strissel KJ, Powers JF, Layer A, Carpinito G, Tischler AS (2008) Virchows Arch 453:301–306. 10.1007/s00428-008-0634-5

37. Handra-Luca A, Belleannee G, Straub B (2019) Psammomatoid calcification-rich oncocytic thyroid adenoma with clear-cell change. Clin Pathol 12: 1–4. 10.1177/2632010X19829251

38. Itabe H, Yamaguchi T, Nimura S, Sasabe N (2017) Perilipins: a diversity of intracellular lipid droplet proteins. Lipids Health Disease 16:83. 10.1186/s12944-017-0473-y

39. Eckhardt M (2025) Molecular interactions at lipid droplet–mitochondria membrane contact sites in mammalian cells. Lipidology 2:16. 10.3390/lipidology2030016

40. Najt CP, Khan SA, Heden TD, Witthuhn BA, Perez M, Heier JL, Mead LE, Franklin MP, Karanja KK, Graham MJ, Mashek MT, Bernlohr DA, Parker L, Chow LS, Douglas G. Mashek DG (2020) Lipid droplet-derived monounsaturated fatty acids traffic via PLIN5 to allosterically activate SIRT1. Molecular Cell 77:810–824. 10.1016/j.molcel.2019.12.003

41. Neel MJ, Soo T, Nguyen I, Vukalovich N, Huang W, Ghahremani S, Keshvardoost K, Chen S, Muttalib Z, Won S, Khan S, Phelan M, Johnson BA, Monuki ES (2026) Individual and Alzheimer’s disease-related differences in Biondi body amyloid 3-D morphologies in human choroid plexus epithelial cells. bioRxiv 2026.12.02.770912. 10.64898/2026.12.02.770912

42. Seifert EL, Estey C, Xuan JY, Harper M-E (2010) Electron transport chain-dependent and -independent mechanisms of mitochondrial H2O2 emission during long-chain fatty acid oxidation. J Biol Chem 285:5748–5758. 10.1074/jbc.m109.026203

43. Neel MJ, Espericueta NV, Gora A, Yeung JM, Nguyen AA, Chan JZ, Huang W, Ghahremani S, Zebroski J, Sousa J, Schacherl N, Ehsani K, Magana-Ramirez CM, Gillen D, Johnson BA, Monuki ES (2026) Negative association between nodular stromal fibrosis and large lipid droplets in human choroid plexus epithelial cells. bioRxiv 2026.11.12.766290. 10.64898/2026.11.12.766290

